# The *Drosophila* peritrophic membrane is maintained by consistent production of chitin and mucins in the proventriculus

**DOI:** 10.64898/2026.12.08.772358

**Authors:** Ben Ewen-Campen, Norbert Perrimon

**Affiliations:** Department of Genetics, Blavatnik Institute, Harvard Medical School, Boston, MA 02115, USA; Howard Hughes Medical Institute, Boston, MA 02115, USA

## Abstract

The insect midgut epithelium is protected from damage and infection by a specialized, noncellular lining called the peritrophic membrane (PM). The PM is a multilayered structure composed of chitin, glycoproteins and other factors, yet remarkably few studies have functionally interrogated the dynamic process by which it is produced. Here, we provide the first functional genetic studies in the adult fruit fly of *Chs2*, the enzyme that produces chitin in the *Drosophila* PM, and we use live-imaging to directly visualize PM production and migration *in vivo*. Our data provide functional confirmation of previous proposals that PM chitin is produced in a structure at the anterior of the midgut called the proventriculus, and that *Chs2* knockdown specifically in the proventriculus reduces chitin throughout the midgut, ultimately compromising PM function as a barrier to infection. Using live tracking of photoconverted PM components *in vivo*, we estimate that this structure is produced continually in the proventriculus at a rate consistent with replacing the entire midgut-length PM at least daily. Altogether, these studies demonstrate that the function of the adult PM requires the continuous, high-volume production of chitin and presumably other PM components in the proventriculus.

## Introduction

The insect midgut is the only tissue which regularly contacts the external environment yet which is not protected with cuticle (Tellam et al., 1999), and it thus requires specialized protection from environmental challenges (Hegedus et al., 2009; Lehane, 1997). This protective function is provided by the peritrophic membrane (PM), a semipermeable, noncellular matrix which lines the inside of the insect midgut like a sleeve, separating the contents of the gut lumen from the midgut epithelium (**Figure 1**) (Hegedus et al., 2009; Lehane, 1997). Structurally, the PM contains a distinct chitin-rich layer thought to form a scaffold, as well a matrix of mucins and other heavily glycosylated proteins, crosslinking factors such as peritrophins, and numerous other proteins (Hegedus et al., 2009; Lehane, 1997; Tellam et al., 1999). The PM plays critical roles in digestion and protection from pathogens, toxins, and physical damage, and is also a potential target of arthropod control efforts (Wang and Granados, 2001).

**Figure 1.**
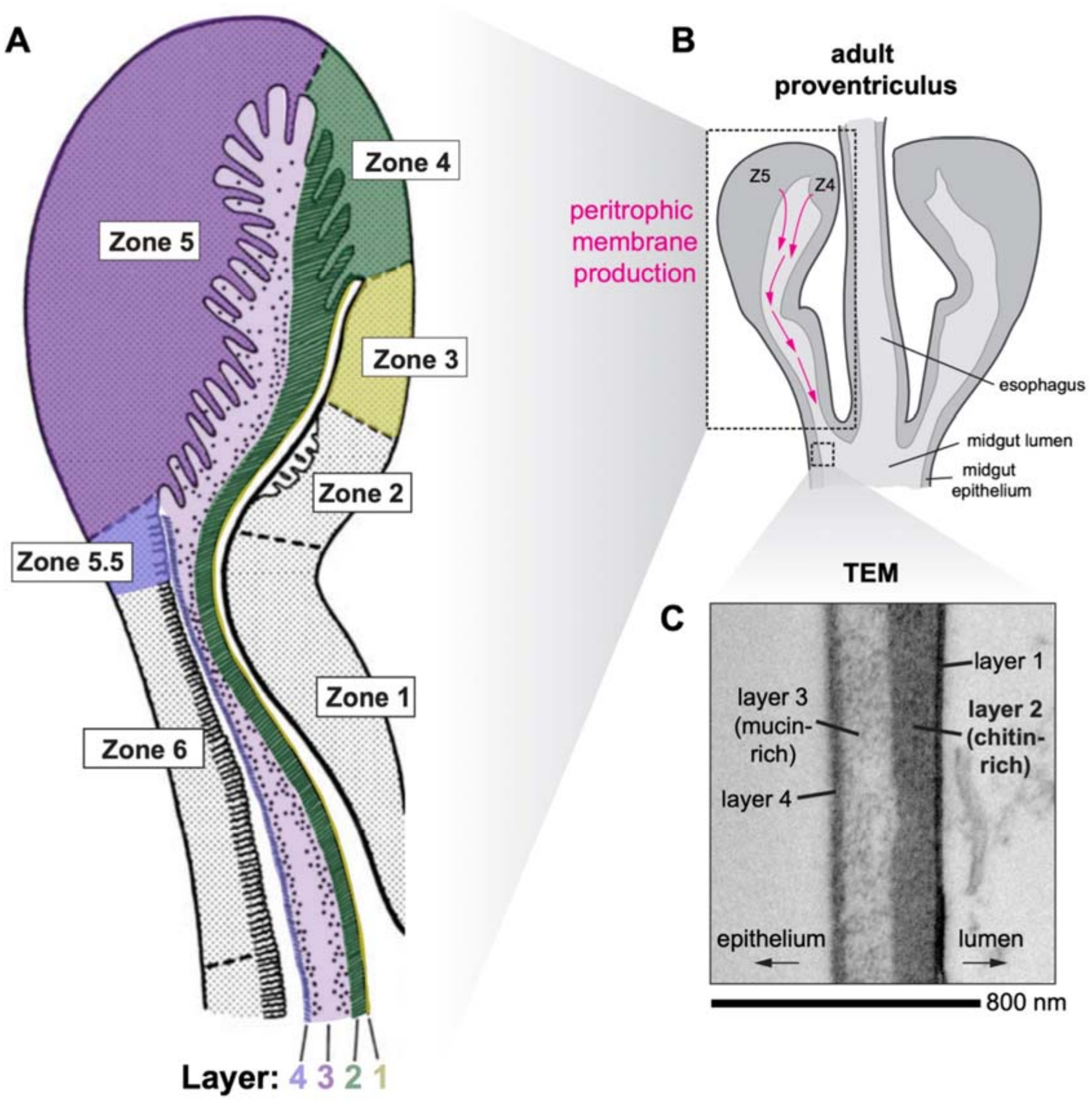
Peritrophic membrane (PM) production in the proventriculus. (A) Illustration of PM production within the proventriculus. Zones 1-6 are cellular epithelium, and the PM is shown being secreted into the lumen. The chitin-rich Layer 2 of the PM is produced by Zone 4 cells, and mucin-rich Layer 3 is produced by Zone 5. The left half of the proventriculus is shown, with anterior up and the esophagus and gut lumen to the right. Underlying drawing is modified from (King, 1988) (B) Illustration of the entire proventriculus, with magenta arrows indicating the direction of PM production in the lumen. Z4 = Zone 4, Z5 = Zone 5. (C) Transmission electron micrograph (TEM) of the four-layered PM, with each of the four layers indicated. Lumen is to the right, midgut epithelium to the left.

Based on descriptive ultrastructural studies, the *Drosophila melanogaster* PM is proposed to be produced in a specialized structure at the foregut-midgut juncture known as the proventriculus, and to then continuously migrate posteriorly through the midgut (**Figure 1**) (King, 1988). Classical descriptive studies across different insect Orders refer to this mode of PM production as “Type II,” in contrast to Type I PM production found for example in mosquitoes, beetles, Orthopterans and many other insects, in which chitin and other PM factors are produced along the length of the gut epithelium, and which then delaminate to form the PM along the length of the gut (Hegedus et al., 2009; Lehane, 1997). The *Drosophila* PM contains four discrete layers visible under transmission electron microscopy, with each layer proposed to be produced by distinct populations of cells within the proventriculus (**Figure 1A,B,C**) (King, 1988). However, the dynamics of this process has never been directly visualized *in vivo*, and there have been remarkably few functional studies of PM production. Thus, many basic questions about PM production remain unanswered.

Chitin, a key component of the PM, is a polymer composed of linear N-acetylglucosamine (GlcNAc) molecules bound by β-(1-4) glycosidic bonds, which are further arrayed into either parallel or anti-parallel microfibrils (Liu et al., 2019; Zhu et al., 2016). The *Drosophila* genome encodes two chitin synthase enzymes: Kkv (chitin synthase A) and Chs2 (chitin synthase B). Kkv produces the chitin found in the exoskeleton, trachea and tendons, whereas the chitin layer of the PM is synthesized by Chs2, which is specifically expressed in a cell type within the proventriculus called Zone 4 (**Figure 1A,B**) (Bertran-Mas et al., 2025; Ewen-Campen et al., 2026; Zhu et al., 2024). A recent study found that the two chitin synthases cannot functionally replace one another, indicating that they function via distinct molecular mechanisms and/or with different co-factors (Bertran-Mas et al., 2025).

To date, there has been just one functional genetic study of *Chs2* in *Drosophila*, and this study focused exclusively on larval stages, due to the fact that *Chs2* loss-of-function deficiency strains do not survive to adulthood (Bertran-Mas et al., 2025). This study demonstrated that, in the larvae, *Chs2* activity in the proventriculus, but not in the midgut, is necessary and sufficient for chitin deposition along the length of the larval midgut (Bertran-Mas et al., 2025), in support of previous descriptive work indicating Type II PM production. *Chs2* loss-of-function phenotypes have not been described in the adult fly, and the effect of chitin loss in the adult PM therefore remains unknown. Additionally, basic descriptive facts about PM synthesis, including its rate of production and migration, remain unknown, as well as whether the chitin of the PM may be additionally produced or modified in the midgut, as has been suggested by some studies (Katheder et al., 2023).

Here, to address these questions, we provide direct visualization of PM formation *in vivo*, as well as loss-of-function studies of *Chs2* in the adult proventriculus using newly generated RNAi reagents. We first show that endocycle-amplified transcription of *Chs2* and other chitin-related genes is central to the function of the adult proventriculus. We then provide an estimate for the speed of PM production and travel through the midgut, based on live imaging data of an endogenously-tagged PM protein. Next, we knock down *Chs2* function in the proventriculus, and show that this leads to disruptions in chitin deposition and PM along the length of the midgut. We show that chitin is not essential for the formation of a morphologically distinct PM structure, but that chitin-depleted PMs are greatly reduced in their ability to protect against oral pathogens. Altogether, these results provide direct functional evidence that the *Drosophila* PM is continuously produced in the proventriculus at a remarkably rapid rate, and that chitin of the PM requires continuous production in the adult proventriculus via Chs2.

## Results and Discussion

### Transcription of *Chs2* and chitin-binding protein genes is key to the function of the adult proventriculus

The adult proventriculus is organized into functionally distinct “zones” based on cellular morphology, transcriptional identity, and presumed function (Ewen-Campen et al., 2026; King, 1988; Zhu et al., 2024). Specific zones are proposed to synthesize and secrete separate components of the PM, which then align to form the four-layered matrix of the PM (**Figure 1A,C**).

Zone 4 is a donut-shaped ring of cells surrounding the anterior esophagus, and its cells possess highly secretory microvilli protruding into the proventriculus lumen, which is continuous with the midgut lumen (**Figure 1A,C**) (Ewen-Campen et al., 2026; King, 1988; Zhu et al., 2024). Zone 4 is highly enriched for transcription of *Chs2* and is therefore presumed to be the source of the chitin that contributes to Layer 2 of the PM (Ewen-Campen et al., 2026; King, 1988; Zhu et al., 2024). Zone 5, which comprises the bulb-shaped dome of the proventriculus, is enriched for genes including multiple mucins (Zhu et al., 2024), and is believed to synthesize and secrete the mucin-rich, heavily glycosylated matrix found in Layer 3 of the PM. Layer 1 and Layer 4 are both very thin, electron-dense layers which bound the PM and are proposed to emanate from from the cells immediately adjacent to Zones 4 and 5, respectively (**Figure 1A,B,C**) (King, 1988; Zhu et al., 2024).

We previously showed that the cells in Zone 4 are unique amongst proventriculus cell types in that they continuously increase in ploidy as they endocycle throughout the adult fly’s lifespan, and this endocycling is required during aging to maintain wildtype levels of chitin and PM synthesis (Ewen-Campen et al., 2026). We hypothesized that Zone 4 endocycling allows for increased transcription of key components of chitin synthesis.

To test this directly, we performed bulk RNAseq on dissected proventriculi from flies in which Zone 4 endocycling was inhibited (*71F06-Gal4, tubGal80^ts^, UAS:2XEGFP* > *InR RNAi* to specifically block insulin signaling and endocycling in Zone 4) versus control flies in which these cells endocycle as normal (**Figure 2A**). After 14 days at 29°C to induce RNAi expression, we dissected ∼80 proventriculi from each condition, in biological triplicate, and used bulk RNAseq to identify differentially expressed genes (DEGs) using a fold cutoff of 2X and an uncorrected *p*-value of 0.05 (**Supplemental Table 1**). This experiment allows us to identify genes that are amplified by endocycling in Zone 4, with the caveat that the signal may be diluted because Zone 4 only accounts for a subset of the whole proventriculus.

**Figure 2.**
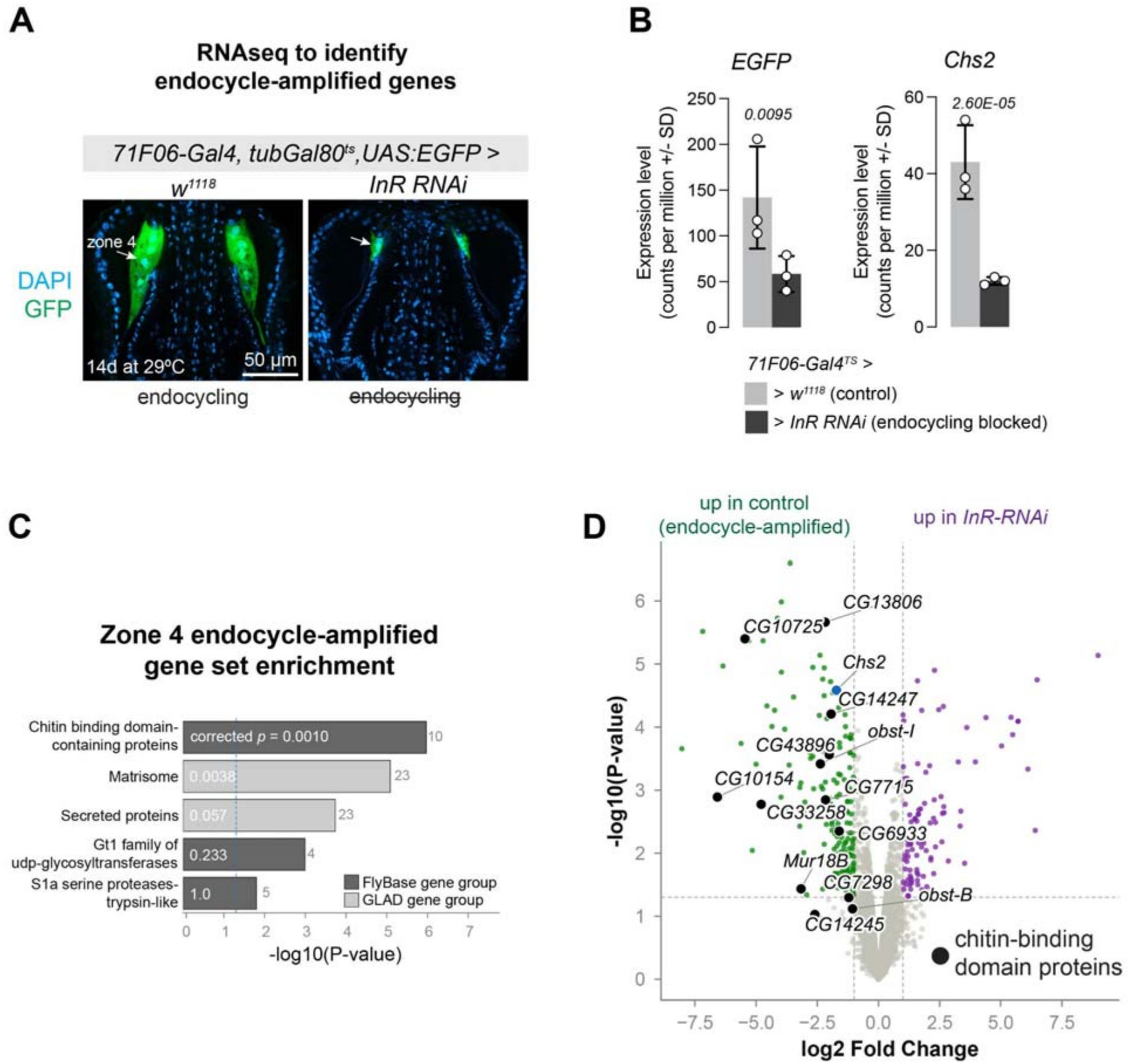
*Chs2* and chitin binding-domain proteins are amplified by endocycling in the proventriculus. (A) Bulk RNAseq experimental design. RNAseq was performed on proventriculi of two genotypes: *71F06-Gal4, tubGal80^ts^, UAS: 2XEGFP* > *w^1118^* (control) or *UAS:InR-RNAi* (Zone 4 endocycling inhibited), following 14 days at 29°C to induce RNAi expression. (B) Transcription of *EGFP* and *Chs2* are significantly reduced upon inhibition of endocycling. Uncorrected *p-*values are shown. (C) PANGEA gene set enrichment amongst DEGs identified with a cutoff of 2x foldchange and uncorrected *p-*value of 0.05, and with a minimum of four genes per gene group. (D) Volcano plot of differential gene expression, with 10 chitin-binding domain proteins identified as black circles, as well as an additional three such genes that did not meet the *p-*value cutoff. *Chs2* is indicated as a blue circle.

As expected, we found that control flies were significantly enriched for *EGFP* (*71F06-Gal4* drives *EGFP* specifically in Zone 4) and for *Chs2* (**Figure 2B**), indicating that these genes are transcriptionally upregulated via endocycling. We then used the PANGEA gene set enrichment tool (Hu et al., 2023) as an unbiased approach to identify significantly enriched gene groups among the DEGs. This analysis identified just two gene categories that were significantly enriched by endocycling at a corrected *p-*value cutoff of 0.05: “chitin binding-domain proteins” (*n =* 10 genes) and “matrisome” (*n =* 23 genes) which refers to genes expressed in the extracellular matrix and which is consistent with the highly specialized function of Zone 4 cells for matrix secretion (**Figure 2C**). Notably, all of the chitin binding-domain proteins identified among all DEGs were enriched in the control samples, indicating that these genes are amplified by endocycling in Zone 4 of the proventriculus (**Figure 2D**). Altogether, these results confirm that transcription of *Chs2* and chitin-interacting genes are key to the function of the proventriculus.

### Live imaging of PM production

We wished to estimate the rate of PM formation in *Drosophila*, in order to better describe the dynamic formation of this structure. Classical studies of the rate of PM production in various insects have estimated remarkably rapid production rates. Becker (Becker, 1978) estimated PM production in the blowfly *Calliphora erythrocephala* and several other dipteran species, in both larvae and adults, and observed rates ranging from 2.2-5.1 mm/hr at 20°C (2.9-7.1 mm/hr at 30°C), consistent with prior estimates made using independent methods (Waterhouse, 1954).

To extend these observations to *Drosophila* adults, we wished to directly visualize and measure the production of the PM. To do so, we sought to tag a PM component with a photoconvertible protein and to visualize its migration *in vivo*. However, chitin itself cannot be protein-tagged because it is an oligopolysaccharide, and typical tools used to visualize chitin (e.g. calcofluor or fluorescently labeled chitin binding-protein [CBP]) cannot be used on live tissue without disrupting chitin function. We therefore sought to endogenously tag another component of the PM, the mucin *Muc68D,* with the photoconvertible protein *Dendra2* (Chudakov et al., 2007; Gurskaya et al., 2006). We chose *Muc68D* because a previous study demonstrated that flies expressing C-terminally tagged *Muc68::EGFP* are viable, and that the tagged protein is highly enriched in Zone 5 and in the PM as it emanates into the midgut (Zhu et al., 2024).

We used the SEED/Harvest method to create and validate a scarless knock-in *Muc68D::Dendra2* line (**Figure 3A**) (Aguilar et al., 2024a; Aguilar et al., 2024b). We developed a method to live-image the proventriculus in a dissected whole gut maintained in Schneider’s medium supplemented with 10% fetal bovine serum, at 25°C. Using this prep, we photoconverted a small region of the PM in the anterior proventriculus lumen, and tracked PM movement posteriorly into the anterior midgut using TrackMate (**Figure 3B,C**) (Ershov et al., 2022; Tinevez et al., 2017).

**Figure 3.**
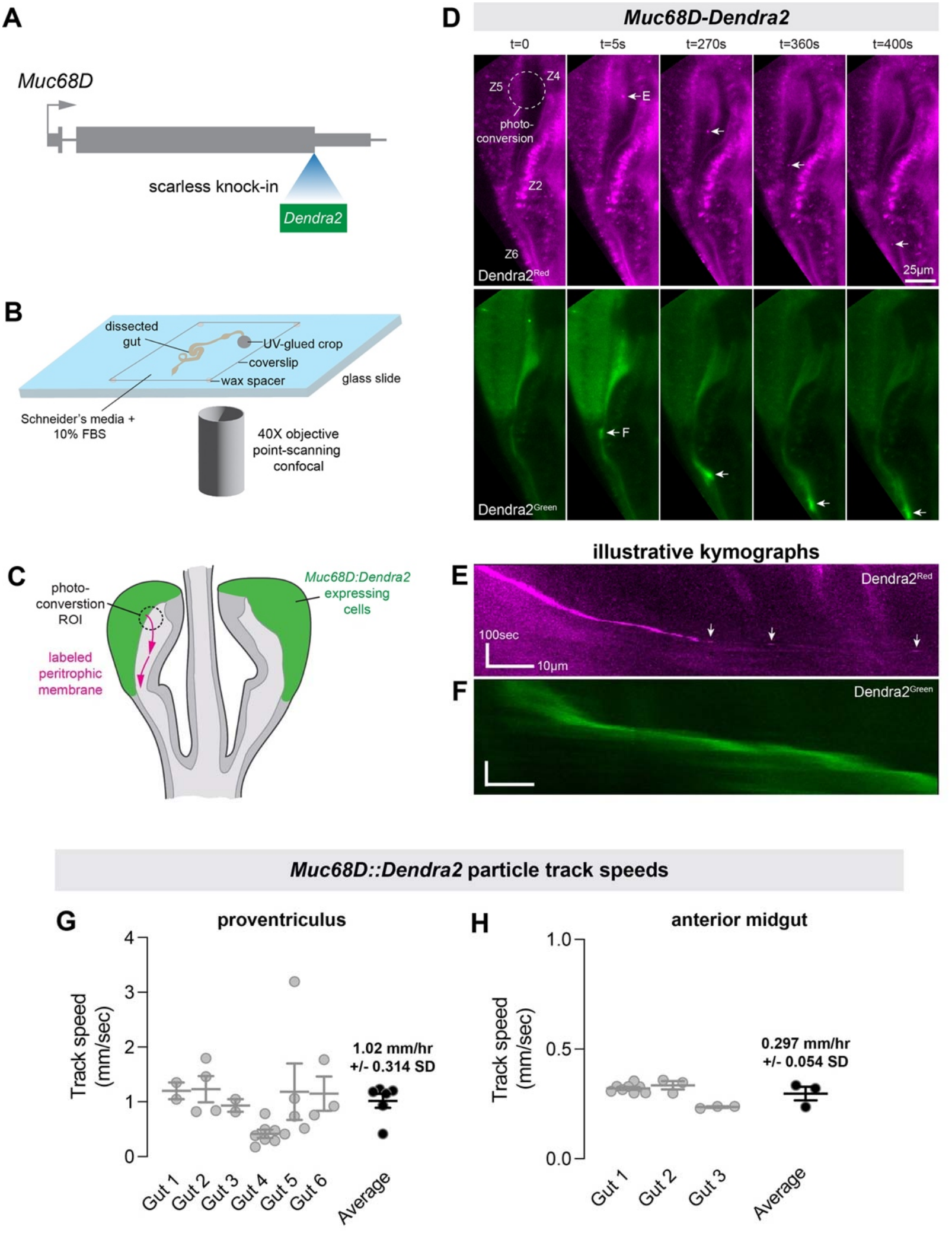
Live imaging of peritrophic membrane production using photoconvertible *Muc68D::Dendra2.* (A) Illustration of enogenously-tagged *Muc68D::Dendra2* construct, not drawn to scale. *Dendra2* coding sequence was knocked-in using scarless editing immediately upstream of the native stop codon. (B) Prep for live imaging used in this study. Entire adult female guts were dissected in Schneider’s medium supplemented with 10% FBS, immobilized on a glass slide by adhering the crop to the slide using UV-cured glue, and imaged on a point-scanning confocal microscope under a coverslip with wax spacers at each corner. (C) Illustration of the proventriculus, indicating *Muc68D* expression in Zone 5 and the region targeted for photoconversion. ROI = region of interest. (D) Representative images from live-imaging experiments of photoconverted *Muc68D::Dendra2*, starting immediately pre-conversion at time = 0. Top row shows photo-converted *Dendra2* (magenta) and bottom row shows uncoverted *Dendra2* (green). Arrows indicate tracked particles moving posteriorly through the proventriculus lumen, with letters indicating the corresponding panels showing kymographs below. Note high levels of background autofluorescence in the red channel. (E,F) Illustrative kymographs demonstrating the continuous posterior movement of particles tracked in (D). Arrows in E indicate rapid movement of a particle as it passages through the narrow region between Zone 2 and Zone 6. Z2, Z3, Z4, Z5 = Zones of the proventriculus. (G,H) Summary of mean *Muc68D::Dendra* particle speeds within and between individuals. Each light-grey dot represents the average speed of a particle along a track, and mean speeds are shown for each individual. Each black dot in the “average” represents the average speed for all tracks measured within one individual sample. Data are shown for *Muc68D::Dendra2* speeds in the proventriculus (G) and in the anterior midgut (H).

In these experiments, we observed that there were frequently discrete puncta of photoconvertible *Muc68D::Dendra2* signal, as well as a more diffuse area of photoconverted *Muc68D::Dendra2* material, and that both puncta and these diffuse areas progressed posteriorly through the lumen of the proventriculus towards the midgut (**Figure 3D, Supplemental Movies 1 and 2**). In the analyses described below, we focus on the discrete puncta because these allow for unambiguous particle tracking, from which we can calculate the speed of each tracked particle within an individual sample, and then average these track statistics between individuals. In addition to tracking photoconverted *Muc68D:Dendra2* (red) puncta, we also found that unconverted (green), discrete puncta behaved similarly to converted puncta, and we included these in our analysis as well in order to increase sample size of tracked particles.

We observed that *Muc68D* puncta in the proventriculus, both photo-converted and naive, migrated posteriorly in a unidirectional fashion, and that particles underwent periods of relative stasis alternating with periods of rapid movement (**Figure 3D,E,F**, **Supplemental Movies 1 and 2, Supplemental Figure 1**). Averaging track speeds across individuals (n = 6 proventriculi), we observed a mean particle speed of 1.02 mm/hr (+/- 0.314 SD) and median speed of 0.73 mm/hr (interquartile range 0.50 - 0.93 mm/hr) (**Figure 3G**). In separate experiments, we observed *Muc68D::Dendra2* puncta in the anterior midgut (n = 3 anterior midguts), just posterior to the proventriculus, and observed an average speed of 0.297 mm/hr (+/- 0.054 SD) and median speed of 0.26 mm/hr (interquartile range 0.21 - 0.32 mm/hr) (**Figure 3H**). This is approximately one third the mean speed observed in the proventriculus, likely reflecting the fact that particles in the proventriculus accelerate as they exit the tissue through the very narrow region between Zone 1-2 and Zone 6 (**Figure 3E**, note the rapid acceleration corresponding to migration out of the proventriculus). Given an average adult female midgut length of 5.5-6mm (Buchon et al., 2013; Miguel-Aliaga et al., 2018), our estimates indicate that, conservatively, the PM in the midgut is replaced approximately every ∼20 hours at 25°C (6mm ÷ 0.297 mm/hr = 20.2hr).

We note that these measurements are from dissected guts maintained in media, not in a whole fly. Thus, the fly is not actively feeding nor is the gut receiving normal neural input from the CNS. Given these caveats, we propose that the PM production rates we observe likely represent a lower bound or an underestimate of *in vivo* rates. Altogether, the observation that PM is produced at this rapid rate underscores why continual, high level transcription of *Chs2* expression is required in the proventriculus throughout the fly’s life (Ewen-Campen et al., 2026).

**New RNAi and emCRISPRi reagents to study *Chs2* function in the adult.**

*Chs2* expression within the proventriculus is restricted to Zone 4 cells (Ewen-Campen et al., 2026; Zhu et al., 2024), but we also observed that *Chs2* is expressed in all enterocytes (ECs) throughout the midgut (**Supplemental Figure 2**). Thus, while the chitin of the adult PM is purported to arise from Zone 4 of the proventriculus, it is unclear whether it may also be supplied by ECs.

A previous loss-of-function study of *Chs2* took advantage of deficiency lines that remove *Chs2* altogether but are lethal during larval stages and thus only allow study of L3 escapers (Bertran-Mas et al., 2025). Using rescue experiments, this study showed that expressing *Chs2* specifically in the larval proventriculus in an otherwise *Chs2-/-* background could fully rescue chitin deposition throughout the midgut, whereas rescuing *Chs2* only in the midgut itself failed to do so. These results indicate that, in the L3 larvae, the chitin of the PM throughout the larval midgut is produced by the proventriculus.

It should be possible to study *Chs2* in adults using RNAi, yet we were unable to identify an existing *Chs2* RNAi stock that reliably reduced *Chs2* transcript levels. We therefore created three new RNAi lines targeting *Chs2*, as well as an independent knock-down strategy using a recently described “embedded CRISPRi” (emCRISPRi) approach to inhibit transcription using dCas9-Mxi-TRD (Fu et al., 2026).

To test knockdown efficiency for these reagents, we used *tubulin-Gal4* to drive *UAS:RNAi* or *UAS:dCas9-MXI-TRD-sgRNA* expression ubiquitously, and measured *Chs2* transcript levels via qPCR in L3 larva (**Supplemental Figure 3A**). Among the RNAi constructs, we found that RNAi constructs #1 and #3 gave the most consistent knockdowns (44% and 64% knock-down, respectively) and thus used these two lines for subsequent analysis. For emCRISPRi, we generated a transgenic fly expressing two sgRNAs flanking the transcription start site (TSS) of *Chs2*, as well as a control line expressing an intergenic sgRNA that we have previously used (Ewen-Campen and Perrimon, 2024). qPCR demonstrated a 78% knockdown compared with controls (**Supplemental Figure 3B**). These RNAi and emCRISPRi lines were broadly viable when crossed to either *Act5C-Gal4* or *tubulin-Gal4*, although we observed moderate variation in survival across lines and conditions (**Supplemental Figure 3C**).

Despite the strong knockdown we observed via qPCR using *emCRISPRi-Chs2,* this approach had non-specific background effects that ultimately precluded its usefulness in our experiments. Specifically, when we expressed control emCRISPRi reagents using *71F06-Gal4, tubGal80^ts^* at 29°C, we observed that over 50% of control flies had highly deformed proventriculi indicative of cell death (**Supplemental Figure 4A**), despite the fact that this sgRNA has been successfully used as a control without issue in other contexts (Ewen-Campen and Perrimon, 2024). We reasoned that this defect was caused by toxicity of high-level overexpression of *UAS:dCas9-Mxi-TRD* at 29°C, and tested whether rearing these flies at 25°C to reduce overall expression levels would mitigate the effect. Indeed, at 25°C, we no longer observed these non-specific defects, but we also found that the *emCRISPRi-Chs2* under these conditions was less effective than RNAi at reducing chitin expression in the proventriculus (**Supplemental Figure 4**). Thus, we ultimately used *Chs2* RNAi-1 and -3 to characterize *Chs2* knockdown phenotypes.

### *Chs2* RNAi in Zone 4 of the proventriculus reduces chitin in the proventriculus and in the midgut

To directly test whether *Chs2* function in Zone 4 is required for chitin production in the proventriculus and midgut, we used *71F06-Gal4, tubGal80^ts^* to drive RNAi expression specifically in Zone 4 and observed chitin and PM using calcofluor and wheat germ agglutinin (WGA), respectively. In control flies, calcofluor staining revealed chitin emanating from Zone 4 and forming a thin layer migrating into the anterior midgut (**Figure 4A**). This calcofluor signal represents a subset of the WGA-staining pattern, which binds not only to chitin but also glycoproteins and other targets enriched throughout the PM (**Figure 4A**).

**Figure 4.**
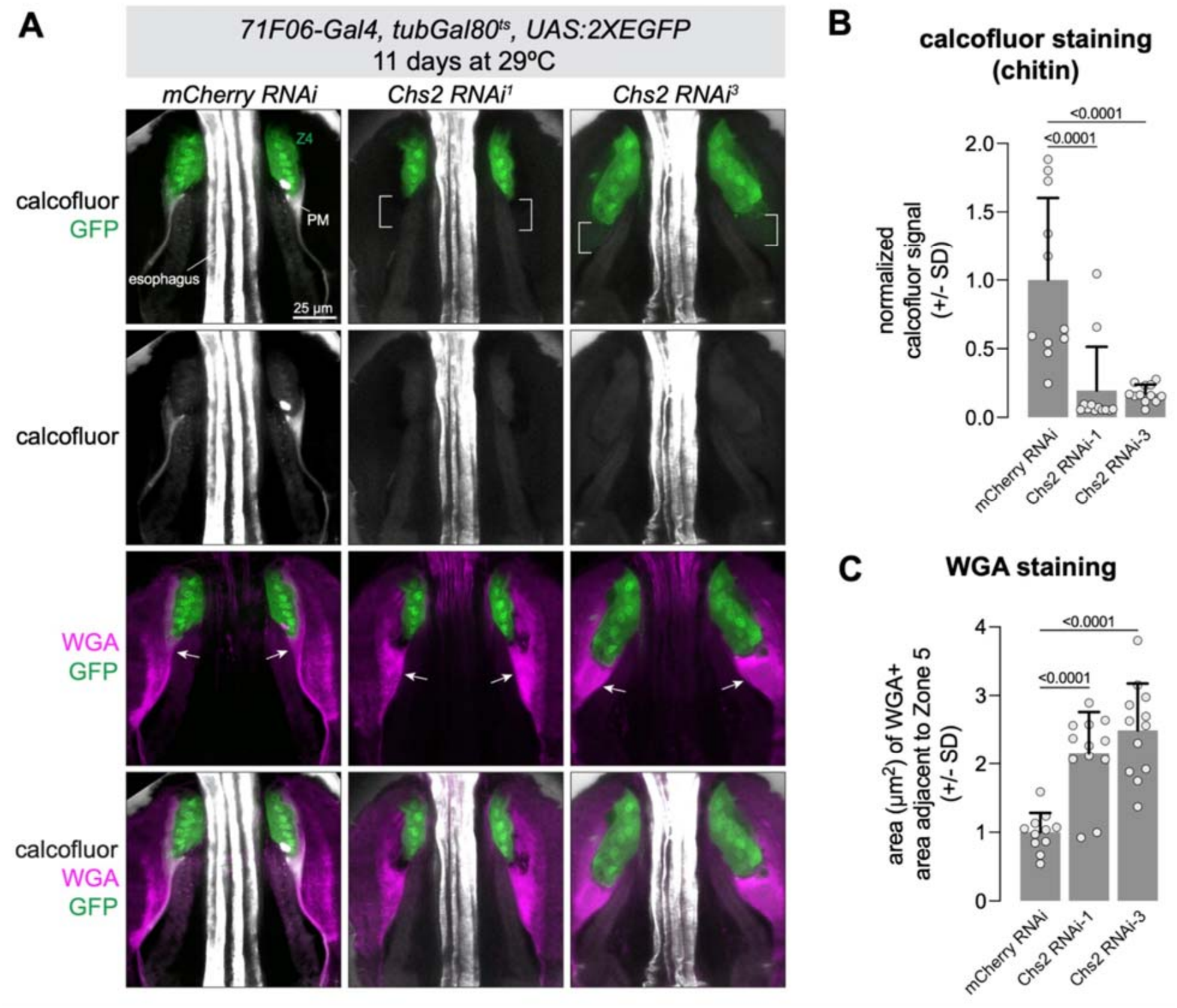
*Chs2* RNAi in Zone 4 of the proventriculus reduces chitin synthesis in the peritrophic membrane. (A) *71F06-Gal4, tubGal80^ts^, UAS:2XEGFP* driving *Chs2-RNAi* in Zone 4 of the proventriculus reduces chitin levels in the proventriculus, detected via calcofluor staining. The esophagus, which is coated in cuticle produced independently of the PM, stains strongly for chitin and serves as an internal staining control. WGA staining, which marks not only chitin but also other heavily glycosylated PM factors is shown in magenta. Anterior is up. (B) Quantification of chitin levels adjacent to Zone 4. Statistical test is an ordinary one-way ANOVA. (C) Quantification of the size of the WGA+ area adjacent to Zone 4. Statistical test is an ordinary one-way ANOVA.

Driving *Chs2-RNAi* in Zone 4 caused a significant, near-complete loss of visible calcofluor staining within the proventriculus (**Figure 4A,B**) for both RNAi constructs. The intensely calcofluor-stained esophagus, which is coated by Kkv-produced cuticle (Bertran-Mas et al., 2025), serves as an internal staining control for calcofluor. Interestingly, we observed that the WGA-stained PM was significantly larger following *Chs2-RNAi* (**Figure 4A,B**), indicating either a compensatory upregulation of other PM factors, or an abnormal accumulation of other PM factors following depletion of chitin that serves as a structural scaffold.

If the proventriculus is the sole or the predominant source of chitin in the adult PM, we should see decreased or disrupted chitin in the midgut following *Chs2-RNAi* in Zone 4. To test this we observed calcofluor and WGA staining patterns in the midguts of these flies (**Figure 5**). In controls, we observed a distinctive calcofluor-positive signal concordant with WGA-staining, indicating a wildtype PM, in both the anterior and posterior midgut (**Figure 5A,B**). In contrast, while *71F06-Gal4, tubGal80^ts^ > Chs2-RNAi* flies revealed a PM that stained strongly for WGA, there was a strong reduction in calcofluor signal in both anterior and midgut (**Figure 5A,B**) (n = 10/10 midguts observed via confocal per genotype). These results indicate that the proventriculus is the major source of chitin in the PM, and that *Chs2* expression in midgut ECs does not compensate for the loss of *Chs2* expression in the proventriculus. Furthermore, the presence of a WGA-positive PM in these flies suggests that a morphologically-defined PM can still form even with greatly reduced chitin production.

**Figure 5.**
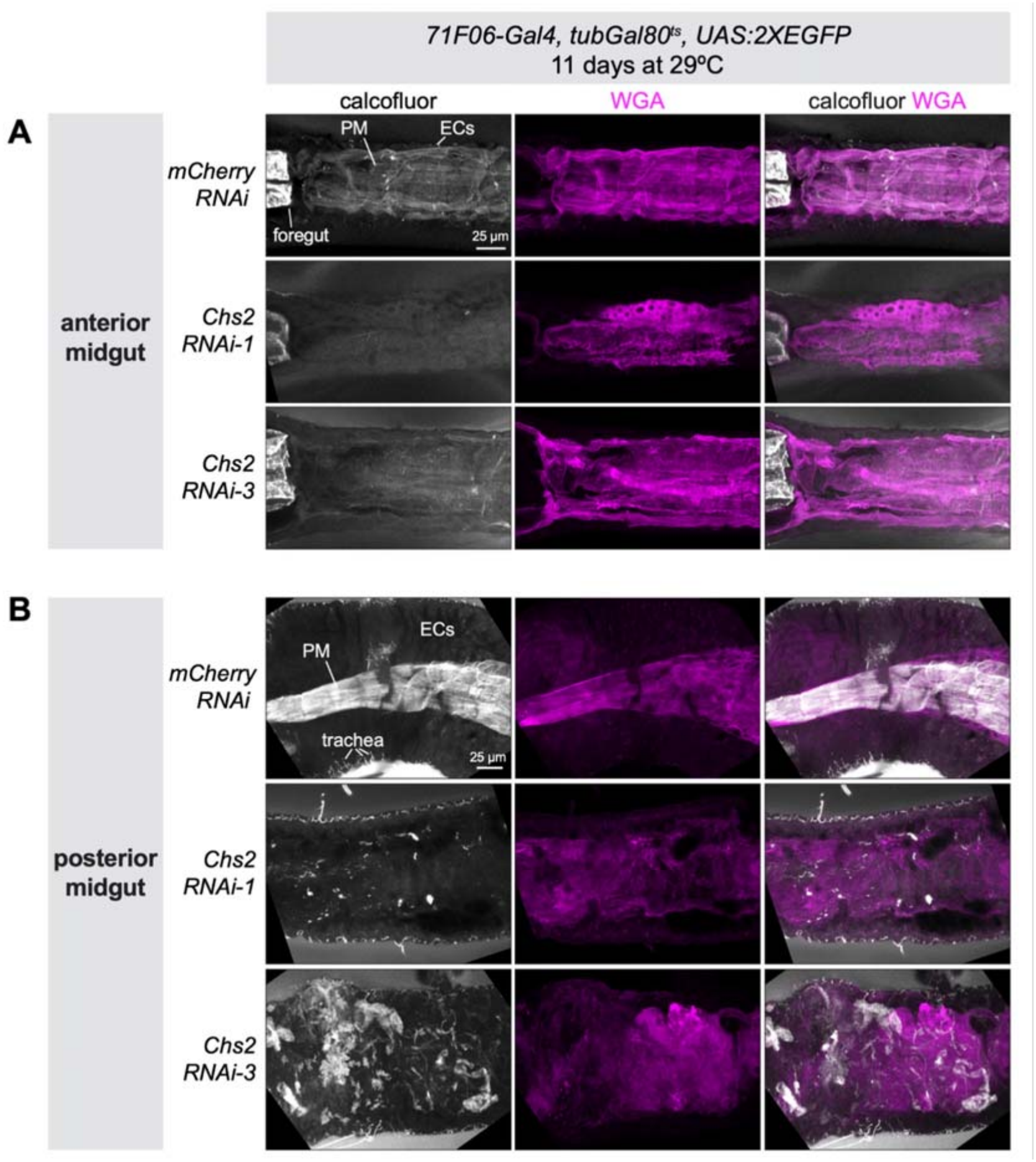
Chitin of the midgut peritrophic membrane requires *Chs2* activity in the proventriculus. *Chs2-RNAi* was driven specifically in Zone 4 of the proventriculus using *71F06-Gal4, tubGal80^ts^, UAS:2XEGFP*, and the PM was examined via calcofluor and WGA staining in the anterior midgut (A) and posterior midgut (B). Representative images are shown from a sample size of n = 10 guts per genotype. Note that in addition to the chitin of the PM, calcofluor also labels chitin in the cuticle lining the foregut, trachea, and ingested objects within the gut lumen. Images are maximum intensity projections of confocal z-stacks. Anterior is to the left.

### The protective function of the PM is compromised by depletion of chitin

Our results thus far indicate that a morphologically distinct, WGA+ PM structure can form even in flies strongly depleted for chitin. To better understand the *Chs2-RNAi* phenotype, we observed the PM lining the anterior midgut under transmission electron microscopy (TEM). In control flies, we observed a four-layer structure including a dark, chitin-rich Layer 2 facing the gut lumen and a lighter-appearing Layer 3 including mucins and other matrix proteins (**Figure 6A**). Upon *Chs2-RNAi*, Layer 2 was seemingly entirely absent, and we instead observed discrete foci of darkly-staining material scattered within Layer 3 which we presume to be small amounts of chitin (**Figure 6A**). These observations are consistent with our WGA and calcofluor staining results, indicating that loss of a continuous, chitin-rich L2 layer does not abolish the adult *Drosophila* PM outright, but instead the PM is a modular structure that can morphologically assemble even upon chitin depletion.

**Figure 6.**
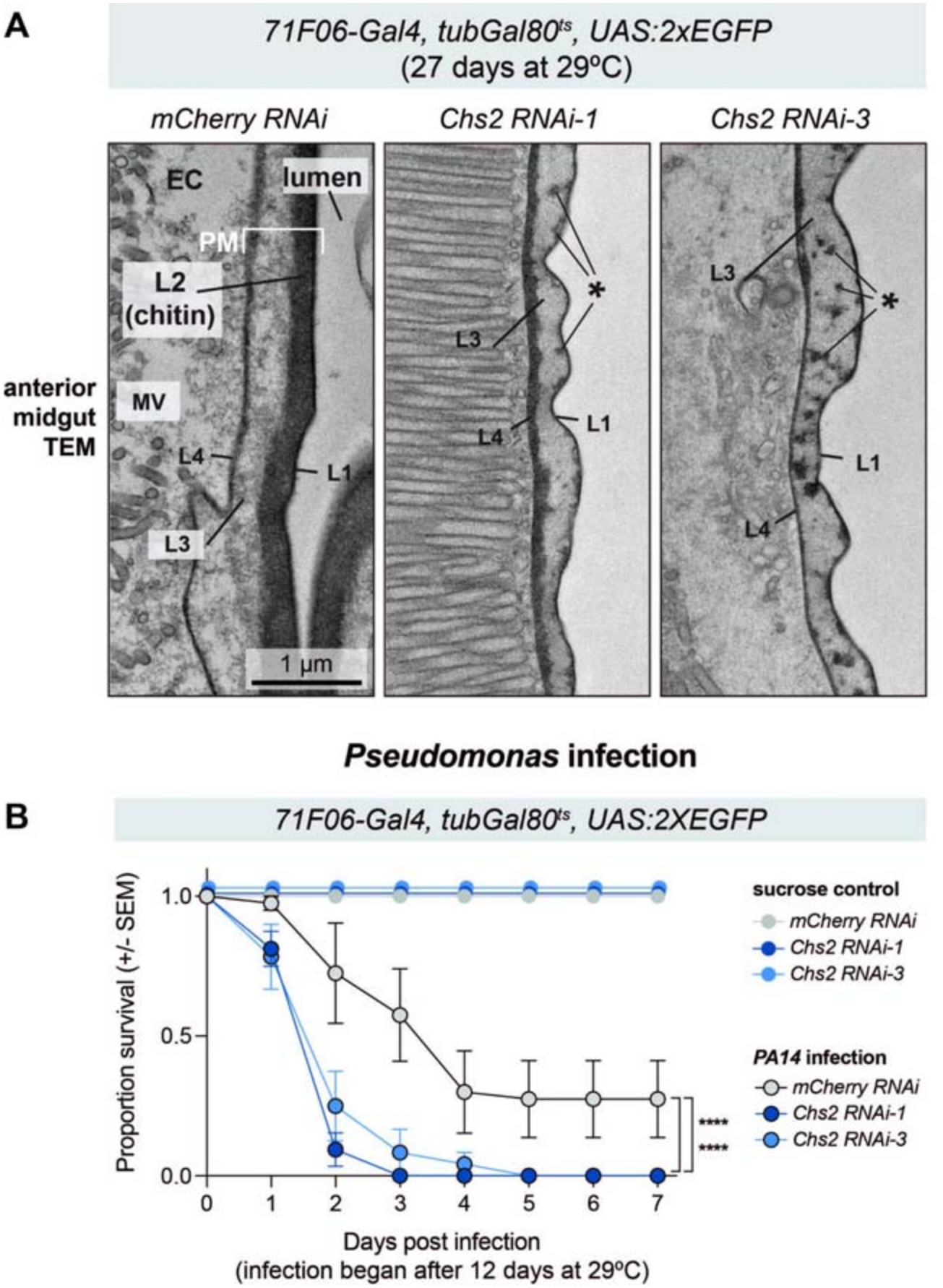
Proventriculus-specific knockdown of *Chs2* disrupts the ultrastructure and protective function of the peritrophic membrane in the midgut. (A) TEM analysis of the PM in the anterior midgut following *Chs2-RNAi* in Zone 4 of the proventriculus. In control flies, a four-layered structure is visible. In *Chs2-RNAi* flies, the darkly-stained L2 layer is absent and instead there are small puncta that resemble chitin scattered throughout the PM (asterixes). MV = microvilli of the ECs. (B) Survival curve of flies following either 5% sucrose treatment (control) or *PA14* infection. Survival curves were statistically compared using a Mantel-Cox log-rank test.

We have previously shown that the function of the PM as a barrier to infectious pathogens can be compromised by reducing endocycling in Zone 4, thus reducing *Chs2* transcription (Ewen-Campen et al., 2026). We therefore wished to test whether *Chs2-RNAi* directly compromises the immune function of the PM. To do so, we exposed *71F06-Gal4, tubGal80^ts^ > Chs2-RNAi* and controls flies (*71F06-Gal4, tubGal80^ts^ > mCherry-RNAi*) to the infectious bacteria *Pseudomonas aeruginosa* (*PA14*) and quantified survival each day post-infection. These genotypes were fully viable upon exposure to 5% sucrose throughout this experiment, but upon *PA14* infection *Chs2-RNAi* flies died at a significantly faster rate than control flies (**Figure 6B**). This indicates that while chitin is not strictly required for forming a morphologically distinct PM, it plays a critical function in maintaining the PM as a protective barrier to infectious bacteria.

### Conclusions

To date, our understanding of PM formation in the adult *Drosophila* has been gleaned almost entirely from descriptive studies, made possible by the elegant structure-function relationship between the anatomy of the zones of the proventriculus and the layers of the PM (King, 1988). Here, we have confirmed via live imaging and functional studies two of the central proposals from these descriptive studies: (1) we show via live imaging that the PM is continuously produced in the proventriculus and that it transits posteriorly into the midgut; and (2) the chitin-rich Layer 2 of the PM is indeed produced, either entirely or predominantly, by Zone 4 via Chs2. Our results are essentially consistent with studies of *Chs2* and PM formation in the L3 larvae (Bertran-Mas et al., 2025), indicating that unlike in some other Dipteran species which have different modes of PM formation in larval versus adult stages (Erlandson et al., 2019; Shao et al., 2001), *Drosophila* PM formation appears to be largely similar across life stages.

We provide the first functional analysis of *Chs2* in the adult proventriculus, and show that knockdown of this enzyme specifically in the proventriculus leads to loss and disruption of chitin not only in the proventriculus but also in the entire midgut, visible via both calcofluor staining and TEM. These results support the contention that the adult *Drosophila* PM is produced in the proventriculus, and that loss of chitin produced by this tissue is not compensated for by *Chs2* expression in the midgut itself. We also show that while *Chs2* RNAi does not abolish the PM altogether, it does compromise the function of the PM as a barrier to infectious bacteria. Altogether, our results provide direct functional genetic evidence that chitin is required to maintain protective function of the PM in the adult *Drosophila* midgut.

Our live imaging data indicates that the PM components migrate at an average rate of 0.297 mm/hr in the midgut and 1.02 mm/hr in the proventriculus, the latter likely being higher due to acceleration through the narrow passage from proventriculus to midgut. Given that these observations were made in dissected tissues rather than intact, feeding animals, we suggest that these average rates be viewed as conservative, low-end estimates for PM production. Thus, the cells in the proventriculus have the remarkable ability to continually synthesize, secrete, and assemble PM components at a rate sufficient to replace the entire midgut-length of PM on at least a daily basis, although previous studies have noted that PM production is affected by exogenous effects such as temperature and feeding status (Becker, 1978; Erlandson et al., 2019). The mechanisms that allow for such enormous synthetic and secretory activity merit further study.

Our observed PM production speeds are lower than those observed for other dipteran species (Becker, 1978). We ascribe this difference to the fact that *Drosophila* is far smaller than the Dipterans studied previously (*Calliphora, Phormia, Sarcophaga,* and *Musca*), and these studies found that rates are correlated with body size (Becker, 1978). Interestingly, the physical forces that drive posterior PM migration remain unknown and will require additional study: namely, whether peristalsis “pulls” the PM posteriorly, or whether continual secretion in the proventriculus “pushes” the PM from the anterior, or a combination of both forces.

Our results indicate that chitin produced in the proventriculus is critical for PM function throughout the midgut, and that *Chs2* expression in the midgut ECs does not compensate for its depletion in the proventriculus. However, our results do not rule out the possibility that chitin and other PM components are also modified or synthesized in the midgut itself. Indeed, there is evidence for PM modification in midgut ECs. A previous study found evidence that PM integrity is compromised in flies lacking nicotinic acetylcholine receptor (nAchR) signaling in the midgut ECs, and that this phenotype requires Synaptogamin 4 (Syt4), a vesicular Ca^2+^ binding protein localized to vesicles within midgut ECs that also contain highly glycosylated cargo including potentially chitin (Katheder et al., 2023). The authors propose that ECs synthesize chitin which is transported in these vesicles to the PM. Our results do not rule such a model out, and the function of Chs2 in the midgut ECs remains unknown.

## Acknowledgements

We thank Jonathan Zirin and Luping Liu of the TRiP facility at Harvard Medical School for generating new *Chs2* RNAi lines, Christians Villalta for fly injections, Rich Binari for assistance with all aspects of fly work, and Hannah Dayton for discussion and pilot experiments regarding *Chs2*, as well as advice with *Pseudomonas* experiments. We thank Praju Vikas Anekal of the Microscopy Resources of the North Quad (MicRoN) facility at Harvard Medical School for assistance with live-imaging and photoconversion, and Maria Ericsson of the HMS Electron Microscopy Facility for assistance with TEM.

## Methods

### Experimental animals

*Drosophila* were maintained on standard lab food, and reared at 18°C, 25°C, 27°C, or 29°C, as described. All experiments were performed on adult, mated female flies. The following previously described transgenic lines were used: *71F06-Gal4* (BL39596), *InR-RNAi* (BL51518), *UAS:2XEGFP* (BL60292), *tubGal80^ts^* (BL7108), and *Chs2^CRIMIC-T2A-Gal4^* (BL93534). Newly constructed *Chs2* RNAi, *Chs2 emCRISPRi*, and *Muc68D::Dendra2* lines are described below.

### RNAseq and bioinformatic analysis

Flies of the genotypes *71F06-Gal4, tubGal80^ts^, UAS:2XEGFP > w^1118^ or > UAS:InR-RNAi* were maintained for 14 days at 29°C, and then dissected in cold 1X phosphate buffered saline (PBS). Proventriculi were manually separated from the crop and the midgut using fine forceps, and collected into DNA/RNA Shield (Zymo). Approximately 80 proventriculi per sample were collected, in triplicate for each genotype. Samples were frozen in DNA/RNA Shield prior to RNA extraction. Proventriculi were homogenized in a Tissuelyser (QIAGEN) using 0.5mm beads, and RNA was extracted using the Quick-RNA Miniprep Kit (Zymo) following the manufacturer’s instructions, including on-column DNAse treatment.

Total RNA was submitted for Plasmidsaurus RNA-Seq (3′ end counting, Illumina NovaSeq X Plus). Gene-level quantification and differential gene expression analysis were performed using the Plasmidsaurus RNA-Seq analysis pipeline, using the *Drosophila melanogaster* (GCA_000001215.4) genome assembly as a reference. For DEG analysis, a 2X fold-change and an uncorrected p-value of 0.05 were used as cutoff. For PANGEA gene set analysis (Hu et al., 2023), a corrected p-value of 0.05 was used to identify significantly enriched gene sets using the FlyBase Gene Set and GLAD Gene Set. A complete list of DEGs is provided in **Supplemental Table 1**.

### Generation of *Chs2* RNAi and CRISPRi lines

Three new sgRNA lines targeting *Chs2* were generated by the Transgenic RNAi Project (Zirin et al., 2020), in the pValium20 backbone (Ni et al., 2011). The following three shRNA sequences were used: #1: TTAAGGTAGACACAGGCCAGA; #2: TTATGTAGTAGATGACTCCGC; #3: ATGTTGGCTATAGTGGAGGGC. These sgRNA constructs were inserted into the attP40 landing site using phiC-integrase transgenesis.

For emCRISPRi (Fu et al., 2026), we generated two transgenic sgRNA lines: a control line targeting an intergenic region that we have successfully used as a control in previous studies (GCAGACAACTGTGATGGCTC) (Ewen-Campen and Perrimon, 2024), and a line expressing two sgRNAs targeting the region immediately surrounding the TSS of *Chs2*: TGCCGAGTGCCAATCAGTTT (straddles the TSS, 3’ end is 4bp downstream of TSS) and TCATGTCTGTGTGGTCCCAT (3’ end is 14bp downstream of TSS). These sgRNAs were cloned into the emCRISPRi plasmid, which also contains the UAS:dCas9-Mxi-TRD construct in which the Mxi and TRD repressor domains are internal to the dCas9 protein rather than terminally-tagged. Both constructs were inserted into the attP40 landing site using phiC-integrase transgenesis.

### Immunohistochemistry, confocal imaging, and image quantification

*Drosophila* guts were dissected in 1X PBS, fixed in 4% paraformaldehyde, then permeabilized with PBS + 0.3% Trion-X (PBST). Staining followed standard protocols using 5% normal goat serum as blocking agent. Chitin was detected using calcofluor white stain (1:100, Sigma-Aldrich), peritrophic membrane was visualized using Alexa647-coupled wheat germ agglutinin (WGA; 1:400, Fisher Scientific) and GFP was detected using rabbit anti-GFP AlexaFluor488 conjugate (1:300; Molecular Probes 1:300). For calcofluor and WGA stainings, tissues were incubated with stain for at least 48 hours at 4°C, which was necessary for reliable staining with these dyes. Tissues were mounted in Vectashield (Vector Labs) or or Prolong Gold (Thermo Fisher Scientific) and imaged on a Zeiss LSM980 confocal microscope through the Microscopy Resources of the North Quad (MicRoN) facility at Harvard Medical School.

Calcofluor and WGA stainings were quantified in FIJI as follows. Confocal z-projections containing four z-slices were created for each sample using Sum Slices. Calcofluor levels were calculated as the mean grey value within a region-of-interest directly adjacent to Zone 4. Each sample was measured on both the left and right side of the esophagus, and the average value was used to represent that sample. The area of WGA+ area was calculated by tracing the contiguous area of WGA+ material adjacent to Zone 4, on both the right and left side of the proventriculus, and averaging these area measurements for each individual. All values are shown normalized to controls.

### Transgenic *Mucin68D-Dendra2* knock-in line

A previous study showed that *Muc68D* can be endogenously tagged with EGFP immediately upstream of the STOP codon without sacrificing function (Zhu et al., 2024), and we thus targeted this location for our *Dendra2* knock-in. To endogenously tag *Muc68D* with *Dendra2*, we used the SEED/Harvest technique for seamless knock-ins (Aguilar et al., 2024a; Aguilar et al., 2024b). We used the “Find CRISPRs v3” tool (Hu et al., 2024) to identify an sgRNA targeting near the 3’ end of the *Muc68D* gene (GCCGCTGGTCAATGCATTTC[TGG]) and cloned this sequence into the pCFD3 vector for *in vivo* sgRNA expression (Port et al., 2014). We synthesized a donor plasmid (GenScript) containing 200bp homology arms immediately upstream and downstream of the final amino acid of the endogenous *Muc68D* gene, and edited an endogenous BsmBI site in the left homology arm using a silent mutation. This donor plasmid contained a double BsmBI cloning site between the two homology arms, as well as the *Muc68D* sgRNA binding site (including PAM) both upstream and downstream of the homology arms in order to linearize the donor construct *in vivo*. We then BsmBI-digested this donor construct as well as the pSEED-Dendra2 plasmid (Addgene 219645), which contains a 3xP3-DsRed fluorescent marker, and ligated the two together using T4 DNA ligase to create a *Muc68D-Dendra2* donor plasmid.

This donor plasmid was co-injected with the *Muc68D-*targeting sgRNA into *attP40-nos::Cas9* flies, and multiple 3xP3-DsRed transformants were recovered and balanced. These transformants were then crossed to the “harvester” stock (Bloomington 604565) which contains *nos::Cas9* as well as synthetic gRNAs designed to remove the 3xP3-DsRed marker and create an in-frame, seamless *Dendra2* protein tag. DsRed-negative flies were screened via PCR to confirm that they were inserted at the correct locus, and that 3xP3-DsRed had been successfully excised.

### Live-imaging and Dendra2 photoconversion

Adult guts, including crop and the entirety of the midgut, were dissected from adult female flies aged less than one week post-eclosion. Guts were dissected on a glass slide in a drop of Schneider’s medium (Gibco) supplemented with 10% fetal bovine serum. To minimize tissue movement, the crop was glued to the slide using UV-cured glue (Bondic UV Glue). A glass cover slip with dental wax spacers at each corner was placed over the gut, and additional media was added to fill the space between the slide and coverslip. Imaging began within 20 minutes of dissection.

Live imaging was performed on a Zeiss Axio Observer Z1 with an LSM980 scan head, using a 40X oil objective. The sample chamber was maintained at 25°C for all imaging experiments. Photoconversion was performed in a defined circular region-of-interest using a 405nm laser, using empirically determined parameters that reliably led to green-to-red conversion (10 iterations of 405nm laser exposure at scan speed of 1.) Images were captured every 5s for between 150-250 iterations, using a very wide pinhole in order to both reduce exposure time and to avoid losing labeled particles due to small movements in the z-direction.

### Tracking and analysis of *Muc68D* particles

Particle tracking was performed in FIJI (Schindelin et al., 2012), using TrackMate (Ershov et al., 2022; Tinevez et al., 2017). Discrete puncta were tracked manually throughout each time-course because pronounced background autofluorescence precluded automated tracking. Points were linked into tracks using “Simple LAP tracker” (average number of points per track = 19.9). Samples in which no trackable particles were present or no movement was detected were discarded. “Edge” speeds were extracted to describe instantaneous particle speeds, shown as a histogram in Supplemental Figure 1. To calculate track-level average and median speeds, track mean and median speed were extracted for each track within a sample and used to calculate individual-level mean and median values for each timelapse. These individual-level values were then used to calculate overall mean and median values across samples. Kymographs were created in FIJI by manually tracing the path of movement of discrete *Dendra2+* particles. Kymographs are shown for illustrative purposes and were not used in calculations.

### Transmission electronic microscopy

Transmission electron imaging and consultation was performed at the HMS Electron Microscopy Facility, following the protocol described in (Kim et al., 2017). Adult females were maintained at 29°C for 27 days, and the proventriculus and anterior midgut were sectioned longitudinally and imaged on a Tecnai G2 BioTwin microscope.

### *Pseudomonas* infection

Infection with *Pseudomonas aeruginosa (PA14)* was performed as described in (Ewen-Campen et al., 2026). RNAi flies were maintained at 29°C for twelve days prior to infection with *PA14.* For each condition, four vials containing 8-10 flies each were established, except for *Chs2 RNAi-3* for which three vials containing *n =* 9,9,9 (sucrose control) and *n* = 8,8,5 (*PA14*) were used.

### Statistical tests

Statistical tests were performed using Prism (GraphPad, v10).

### Use of artificial intelligence software

Claude Code (Anthropic) was used to generate python scripts to produce the gene set enrichment bar chart and the volcano plot shown in Figure 2.

## Supplemental Table Legend

**Supplemental Table 1.** Complete list of differentially expressed genes (DEGs) identified via RNAseq of proventriculi with inhibited endocycling, as shown in Figure 2. Genes are included at a fold-change cutoff of 2 and an uncorrected p-value of 0.05.

## Supplemental Movie Legends

**Supplemental Movie 1.** Example 1 of live imaging of peritrophic membrane migration using photoconversion of the PM-component *Muc68D::Dendra2.* Images were captured every 5 seconds, and begin at the frame immediately preceding photoactivation. Photoconverted *Muc68D::Dendra2* is shown on the left, merged with unconverted (green) on the right. Arrow indicates approximate location of photoconverstion.

**Supplemental Movie 2.** Example 2 of live imaging of peritrophic membrane migration using photoconversion of the PM-component *Muc68D::Dendra2.* Images were captured every 5 seconds, and begin at the frame immediately preceding photoactivation. Photoconverted *Muc68D::Dendra2* is shown on the left, merged with unconverted (green) on the right. Arrow indicates approximate location of photoconverstion.

## Supplemental Figures

**Supplemental Figure 1.**
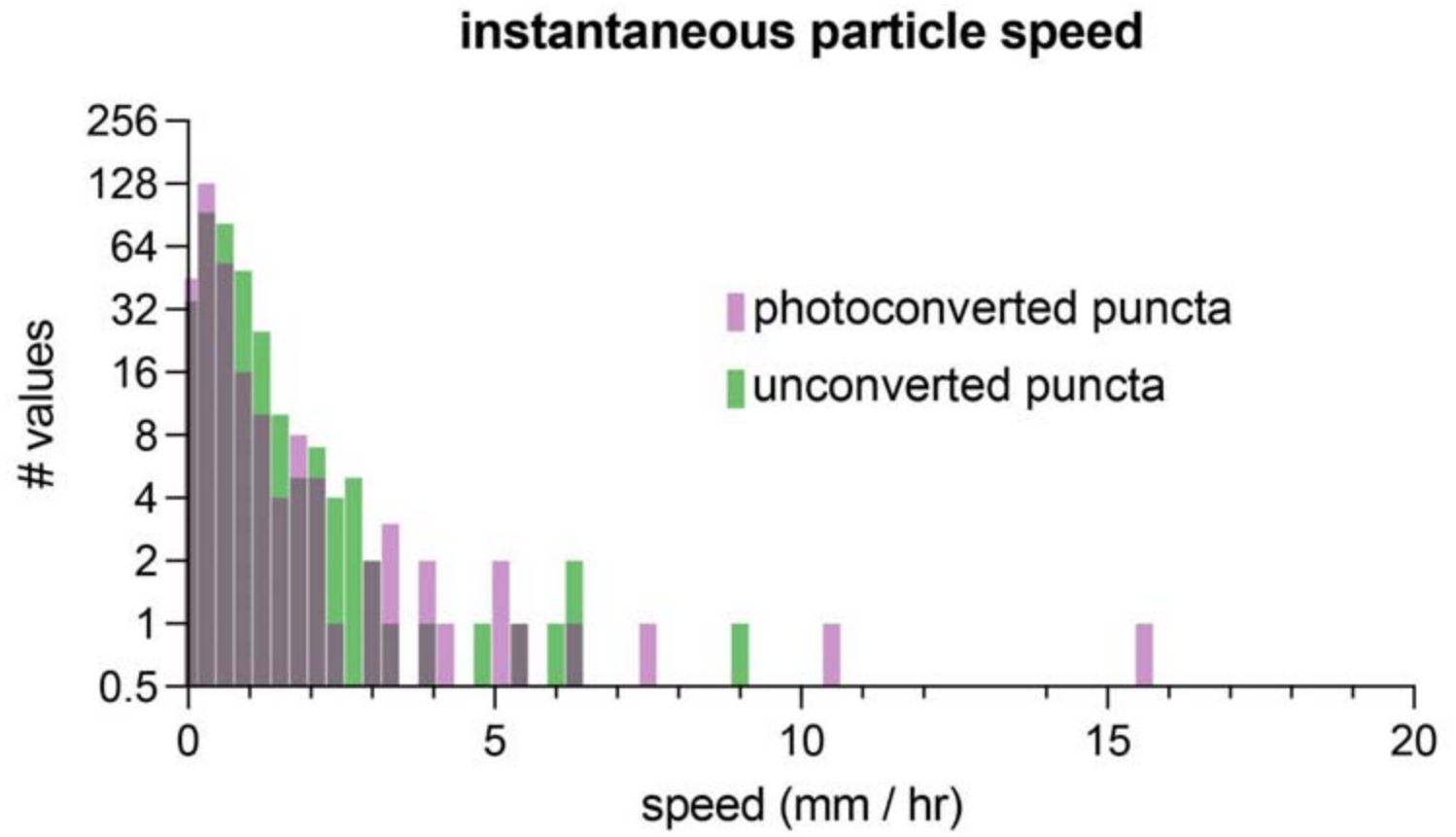
Instantaneous speeds of *Muc68D::Dendra2* particles in the proventriculus. Histogram of each ‘edge’ speed of the tracks recorded for discrete particles of converted and unconverted *Muc68D::Dendra2* particles. The bulk of instantaneous speed measurements are close to zero, reflecting the fact that particles alternate between periods of relative immobility and rapid movement.

**Supplemental Figure 2.**
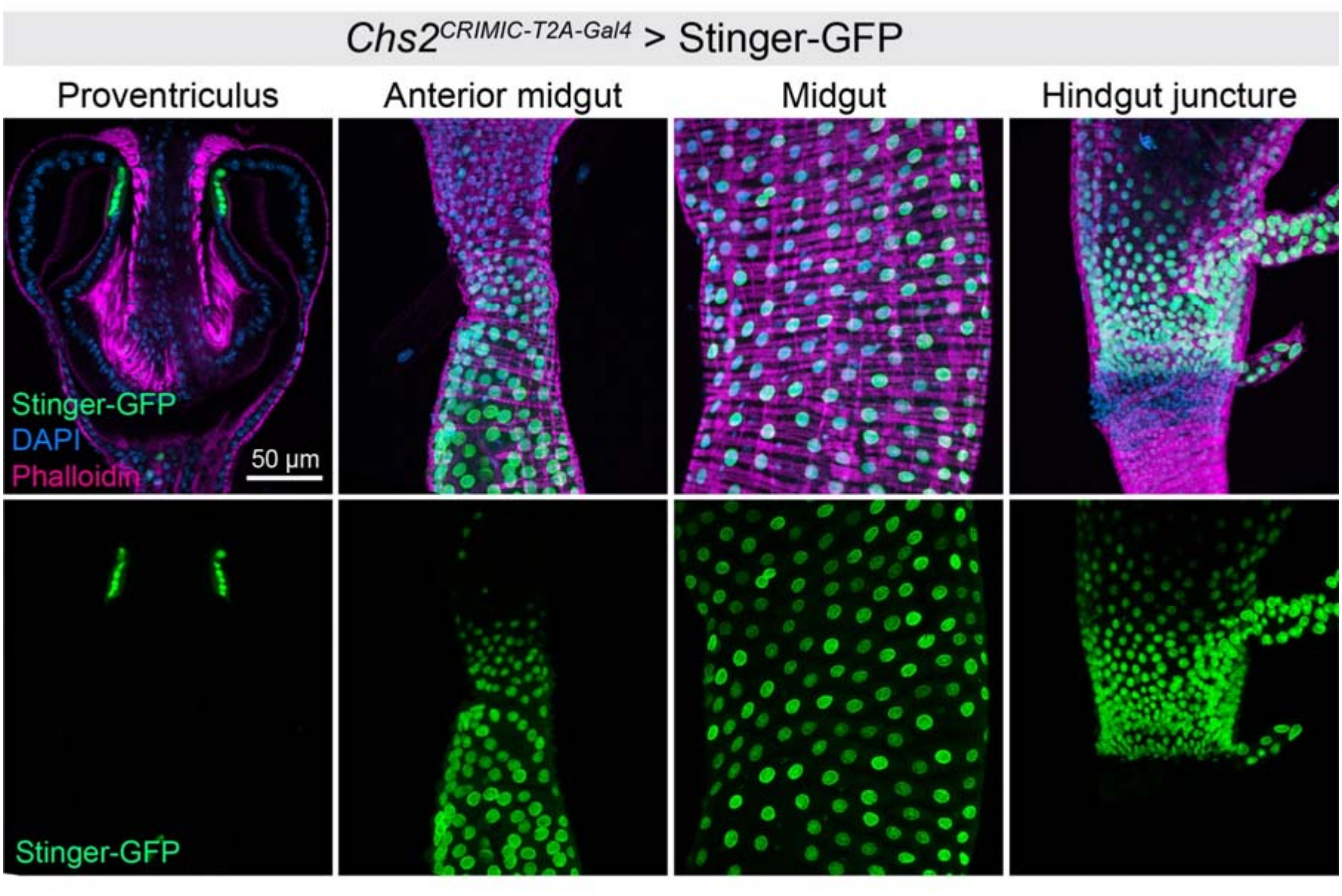
Expression of *Chs2^CRIMIC-T2A-Gal4^* in the proventriculus and midgut. *Chs2^CRIMIC-T2A-Gal4^* drives expression of expression of UAS-Stinger (nuclear-localized GFP) in Zone 4 of the proventriculus, as well as in enterocytes (large nuclei) throughout the midgut and Malpighian tubules. Expression is not seen posterior to the hindgut juncture (right panels). Anterior is up.

**Supplemental Figure 3.**
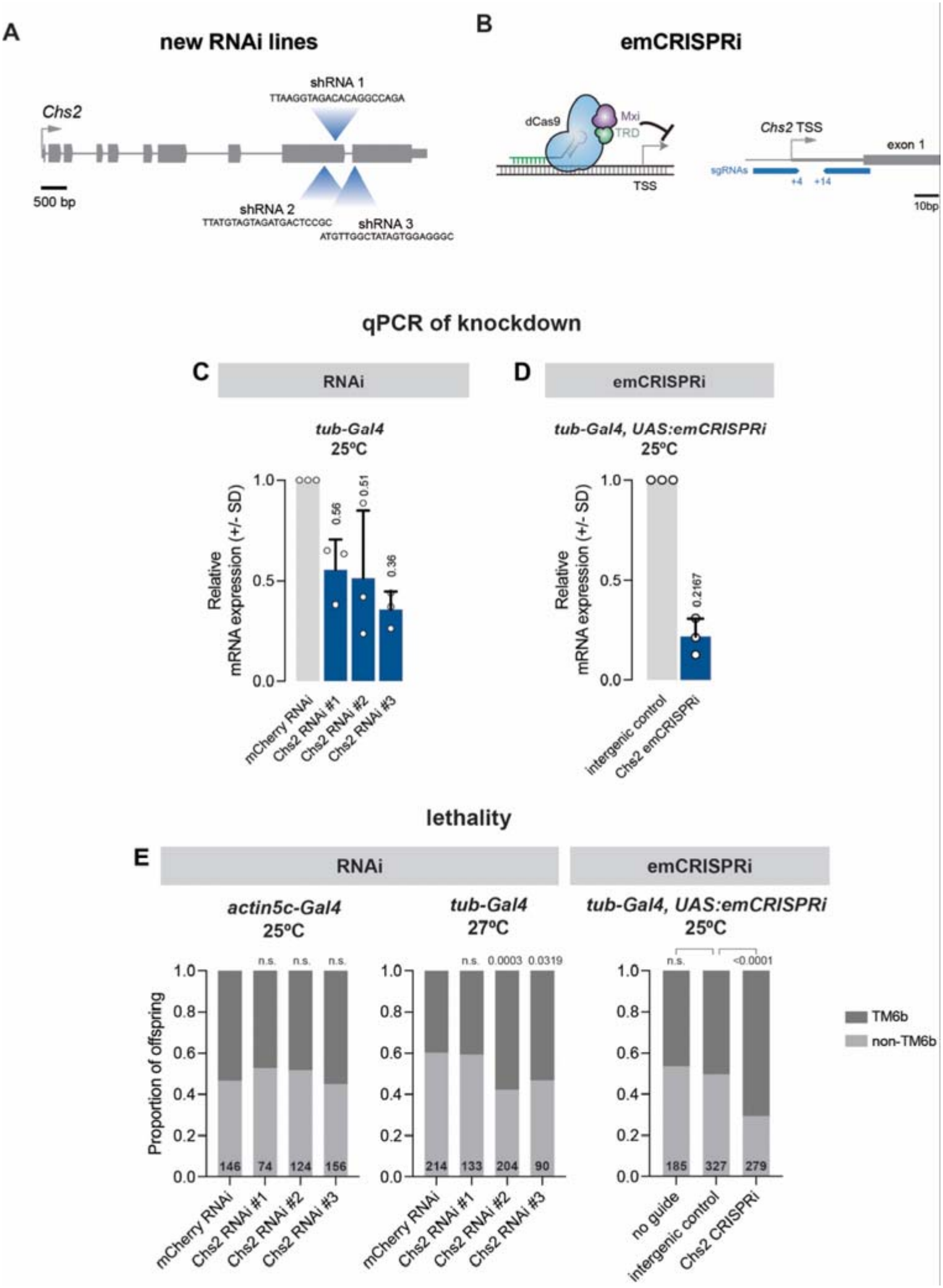
Creation and validation of RNAi and emCRISPRi reagents to study *Chs2.* (A) Diagram illustrating the location of three new RNAi lines targeting *Chs2*. (B) Principle of emCRISPRi (left) and illustration of the location of the two sgRNAs targeting the *Chs2* TSS. (C) qPCR analysis of *Chs2-RNAi* knockdown in whole L3 larva expressing RNAi constructs ubiquitously. (D) qPCR analysis of *Chs2-emCRISPRi* knockdown in whole L3 larva expressing RNAi constructs ubiquitously. (E) Survival-to-adulthood analysis following ubiquitous knockdown of *Chs2* using RNAi (left two charts) or emCRISPRi (righthand chart.) Mendelian expectation is 0.5 proportion of balancer (TM6b) to *Chs2* knockdown flies (non-TM6b). Number of adults scored is shown for each genotype, and statistical comparisons are pairwise Fischer’s exact tests.

**Supplemental Figure 4.**
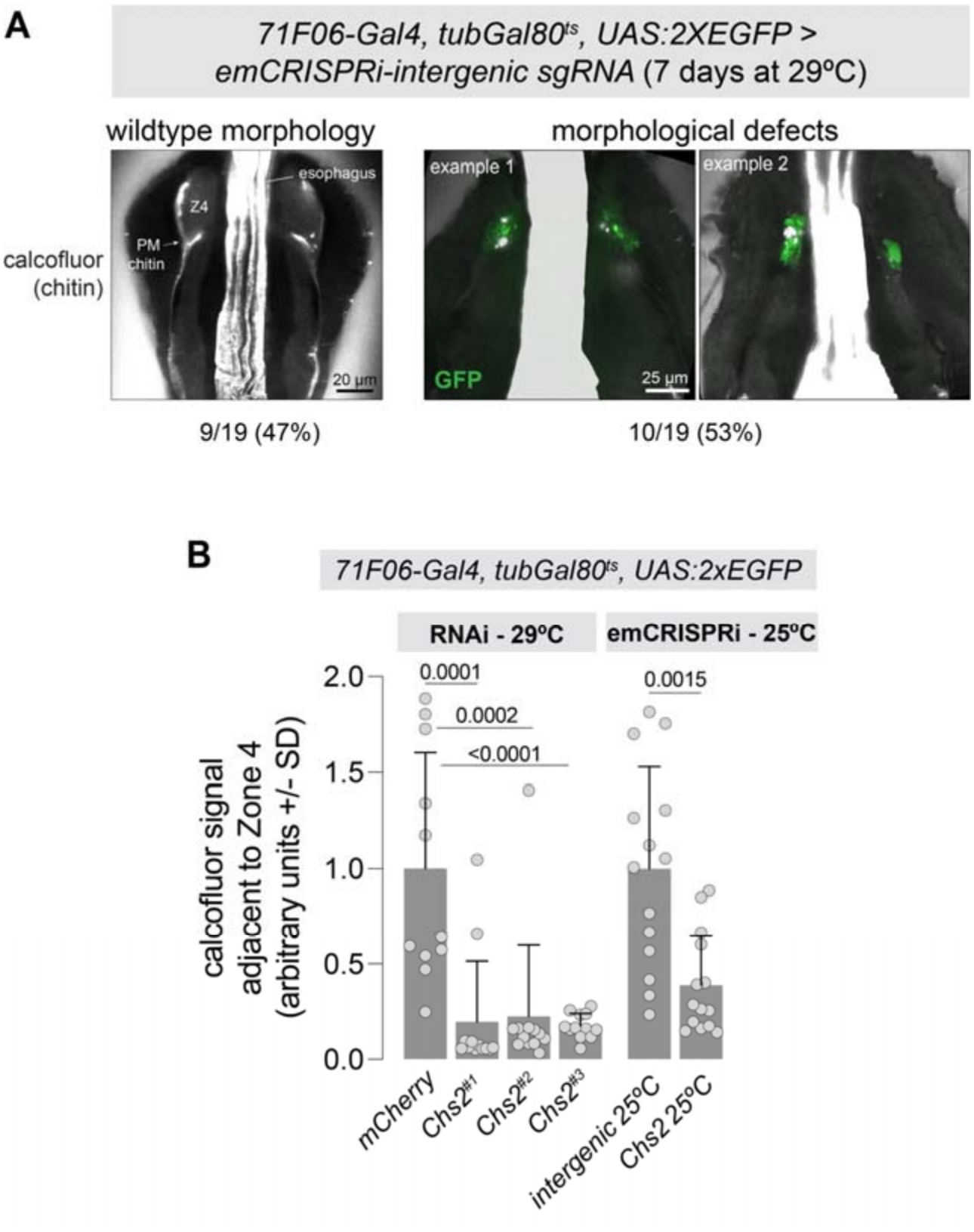
Control *emCRISPRi* line causes cellular defects in the proventriculus at 29°C. **(A)** When the control emCRISPRi reagent *UAS:dCas9-TRD-Mxi-intergenic-sgRNA* is driven in Zone 4 of the adult proventriculus using *71F06-Gal4, tubGal80^ts^* and flies are reared at 29°C, high penetrance morphological defects indicative of cell death occur (right) affecting over 50% of samples. (B) When flies were reared at 25°C to reduce expression of the *UAS:emCRISPRi* transgene (which fully alleviated morphological defects), the approach was less effective than RNAi at reducing chitin levels, measured via calcofluor staining. The RNAi data includes the same data shown for *Chs2-RNAi-1 and -3* in Figures 5 and 6. Statistical tests are ANOVA (RNAi) or unpaired t-test (emCRISPRi).

